# Route of acquisition shapes the spatiotemporal dynamics of maternal microchimeric leukocytes in offspring

**DOI:** 10.64898/2026.12.09.771552

**Authors:** Hamadoun Touré, Madelyn E. Cabán, Brittany Jimena, Emma E. Lederer, Diane M. Rico, Andrea Montiel, Meghan A. Koch

## Abstract

In placental mammals, offspring acquire maternal cells *in utero* and through breastmilk, a phenomenon known as maternal microchimerism (MMc). MMc cells are found across tissues, can persist for decades, and include immune and progenitor cells (1–11). Despite its evolutionary conservation, the biological functions of MMc cells in offspring remain largely unknown (12). This lack of defined functional impacts under homeostatic conditions has precluded efforts to study of the spatiotemporal dynamics of the acquisition of MMc leukocytes, their persistence, their fate, as well as their tissue tropism. Here we report that maternal leukocytes transmitted during gestation and breastfeeding represent different grafts regarding their composition, persistence, proliferative capacity and tissular localization. These findings will inform future functional studies addressing the relative contributions of MMc leukocytes subsets.

## Main text

Given that *in utero* MMc derive from the bloodstream and cross the placenta and that breastmilk MMc derive from the mammary gland, a mucosal tissue, we hypothesized that, according to their mode of acquisition, MMc represent distinct grafts with differential cellular and phenotypic composition, persistence, tissue tropism in the offspring, and potential downstream functional consequences. This led us to comprehensively characterize the spatiotemporal dynamics of *in utero* and breastmilk-acquired MMc leukocytes using diverse mouse models. Firstly, we generated dams in which all hematopoietic cells, including the progenitors, express tdTomato (vav.Cre^+^ x ROSA^lsltdTomato^, referred to as Tomato^vav^). We crossed these dams with wild-type sires, and the resulting Cre- offspring were cross-fostered at birth to vav.Cre^+^ x ROSA^lslzsGreen1^ (Green^vav^) dams in which hematopoietic cells express the zsGreen fluorescent protein **(Fig 1A)**. In this setting, gestation-acquired maternal leukocytes are tdTomato+ whereas the breastmilk-acquired ones are zsGreen+ and the offspring leukocytes remain non fluorescent. Tissues of Cre- littermate offspring were pooled to track maternal-derived leukocytes at different ages, as we did not reliably detect MMc in individual pups.

**Figure 1:**
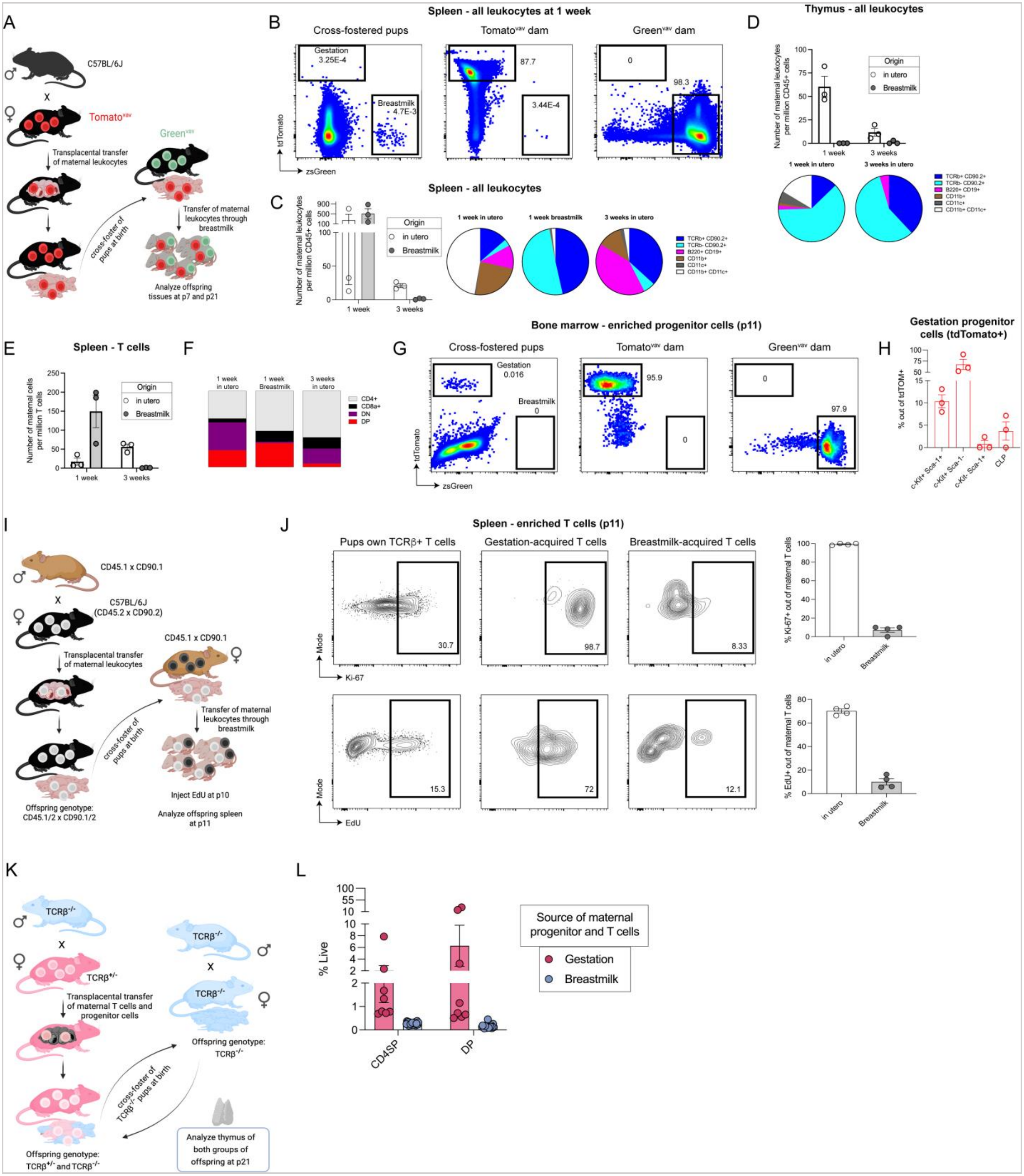
Route of acquisition shapes the spatiotemporal dynamics of maternal microchimeric leukocytes. **(A)** Experimental approach to track maternal leukocytes in offspring tissues. Tomato^vav^: vav.iCre^+^ x ROSA^lsltdTomato^ ; Green^vav^: vav.iCre^+^ x ROSA^lslzsGreen1^. **(B)** Representative flow cytometry plots of the spleen of 1 week old pooled cross-fostered pups, Tomato^vav^ dam or Green^vav^ dam. Pre-gate: Live CD45+. **(C)** Left panel: Frequency of tdTomato+ (in utero) or zsGreen+ (Breastmilk) maternal leukocytes out of total splenic CD45+. Right panel: Pie charts showing the frequencies of different leukocytes subsets among the maternal-inherited leukocytes in the spleen. **(D)** Upper panel: Frequency of tdTomato+ (in utero) or zsGreen+ (Breastmilk) maternal leukocytes out of total CD45+ in the thymus. Lower panel: Pie charts showing the frequencies of different leukocytes subsets among the maternal-inherited leukocytes in the thymus. **(E)** Frequency of tdTomato+ (in utero) or zsGreen+ (Breastmilk) maternal leukocytes out of total T cells in the spleen. Pre-gate: Live CD45+ CD19- B220- TCRβ+ CD90.2+. **(F)** Frequency of different T cell subsets among maternal T cells. DN: CD4- CD8a-; DP: CD4+ CD8a+. **(G)** Representative flow cytometry plots of the bone marrow of 11 days old pooled cross-fostered pups, Tomato^vav^ dam or Green^vav^ dam. Pre-gate: Live CD45+ CD45+ CD19- B220- TCRβ- CD90.2- Ly6G- CD11b-. **(H)** Frequency of different progenitor subsets among tdTomato+ maternal-inherited cells in the bone marrow of cross-fostered pups. CLP: common lymphoid progenitors (CD127+ CD90.2- Sca-1^low^ c-Kit^low^). **(I)** Experimental approach to track maternal T cells in offspring tissues and assess their proliferative capacity. **(J)** Representative flow cytometry plots showing Ki-67 staining (upper panel) or EdU staining (lower panel) in pups own T cells (CD45.1/2 x CD90.1/2), utero-acquired maternal T cells (CD45.2 x CD90.2), and breastmilk-acquired maternal T cells (CD45.1 x CD90.1) in the spleen of 11 days old cross-fostered pups. **(K)** Experimental approach to test the ability of maternal progenitor cells to develop in the thymus of T cell deficient offspring. **(L)** Frequency of CD4+ CD8a- T cells (CD4SP) and CD4+ CD8a+ (DP) out of total thymic live cells. Gestation: TCRβ^-/-^ pups born to TCRβ^+/-^ dam and reared by TCRβ^-/-^ dam; Breastmilk: TCRβ^-/-^ pups born to TCRβ^-/-^ dam and reared by TCRβ^+/-^ dam.

At one week of age, we detected both *in utero* and breastmilk-derived maternal leukocytes in the spleen, with some variabilities across different litters **(Fig 1B, C)**. Notably, in the spleen, breastmilk-acquired leukocytes are almost exclusively CD90.2+ lymphocytes, including TCRβ+ T cells; whereas gestation*-*acquired ones were very rare and primarily included myeloid cells. However, at weaning age (3 weeks), only *in utero*-derived leukocytes were detected. Surprisingly, these cells switched to primarily CD90.2+ lymphocytes and B cells **(Fig 1C)**. A similar trend was observed in the thymus **(Fig 1D)**. Taken together, these results suggest that different subsets of maternal leukocytes have differential tissue tropism and persistence in the offspring according to their mode of acquisition. As an important note, our MMc frequencies might be undervalued, as our gating were stringent to ensure the maternal origin of the cells we analyze.

The predominance of T and B cells among detectable *in utero*-derived cells at weaning, but not during the neonatal period, led us to hypothesize that lymphocyte progenitors are transferred during gestation and subsequently differentiate in the offspring. Consistent with this, the frequency of *in utero*-derived T cells among splenic T cells increased substantially by weaning **(Fig 1E, F)**, and *in utero*-derived maternal progenitor cells, including hematopoietic stem cells, were detected in the offspring bone marrow at day 10 after birth **(Fig 1G, H)**.

To better characterize maternal T cell dynamics, we used a double congenic fostering approach. Offspring from CD45.2+ CD90.2+ dams crossed to CD45.1+ CD90.1+ sires were cross-fostered at birth to CD45.1+ CD90.1+ dams. In this setting, T cells from heterozygous CD45.1/2+ CD90.1/2+ offspring can be distinguished from *in utero*-derived CD45.2+ CD90.2+ and breastmilk-derived CD45.1+ CD90.1+ maternal cells T cells **(Fig 1I)**. This approach, although having more background noise compared to the fluorescent reporter models, confirmed that breastmilk-derived T cells are mainly detectable in the spleen during the first week of life, contrarily to the *in utero*-acquired ones that expanded by weaning age and a similar trend was observed in non-lymphoid organs such as the gut (data not shown).

To directly test whether gestation and breastmilk-acquired T cells have intrinsic proliferative properties, we analyzed pooled spleens of cross-fostered pups and assessed two proliferation markers. Strikingly, both with EdU incorporation assay and Ki67 staining showed that the gestation-derived T cells are more proliferative than the breastmilk-derived ones **(Fig 1J)**.

To investigate the functional impact of the *in utero*-acquired hematopoietic progenitor cells, we implemented a model in which the only source of conventional αβ T cells (and TCRβ+ developing thymocytes) is from *in utero* or breastmilk maternal origin. TCRβ^+/-^ dams (with functional αβ T cells) were crossed to TCRβ^-/-^ sires (lack functional αβ T cells) to obtain both TCRβ^+/-^ and TCRβ^-/-^ offspring. The TCRβ^-/-^ pups were cross-fostered at birth to a TCRβ^-/-^ lactating dam, so these pups only receive functional mature T cells (and their progenitors) during gestation. In parallel TCRβ^-/-^ pups born to a TCRβ^-/-^ dam were cross-fostered to a TCRβ^+/-^ dam, so their only source of T cells is from breastmilk **(Fig 1K)**. We then analyze the thymus of both groups at 3 weeks of age. We found increased frequencies of CD4+ CD8a+ double positive developing thymocytes and mature CD4+ T cells that completed their development, positive and negative selection and are ready to egress from the thymus **(Fig 1L)**. These data indicate that maternal progenitor cells, acquired during gestation, develop into mature T cells and could provide compensatory pools of T cells to immunodeficient offspring.

Overall, this study highlights that maternal leukocytes transmitted during gestation and breastfeeding are fundamentally different regarding their identity, persistence, and tissue tropism. These experiments also represent a resource addressing the liability of different approaches to track rare MMc leukocytes in offspring tissues. From our perspective, on top of flow cytometric identification, additional approaches, such as the recording of physical interaction of maternal cells with offspring’s(11), are necessary to confidently identify MMc. Finally, these findings open new directions for future functional studies addressing biological impact of different subsets according to their mode of acquisition.

## Materials and Methods

### Mice

Specific pathogen-free (SPF) mice were purchased from the Jackson Laboratory or received from Dr Geoffrey Hill as listed in Table 1. All mice were bred and maintained at an American Association for the Accreditation of Laboratory Animal Care (AALAC)-accredited animal facility at the Fred Hutchinson Cancer Center (RRID:SCR_022610) under SPF conditions, and housed in accordance with the procedures outlined in the *Guide for the Care and Use of Laboratory Animals*. All experiments with mice were performed in accordance with the guidelines of the Animal Care and Use Committee at the Fred Hutchinson Cancer Center. All mice were maintained under a 12-h light-dark cycle (7 a.m. to 7 p.m.) and given a standard chow diet (Teklad 2918). All mice were kept on neutral water (pH 6.5-7.5) *ad libitum* except for the TCRbd^-/-^ mice that were on acidic pH water (pH 2.5-3.5).

**Table 1.**
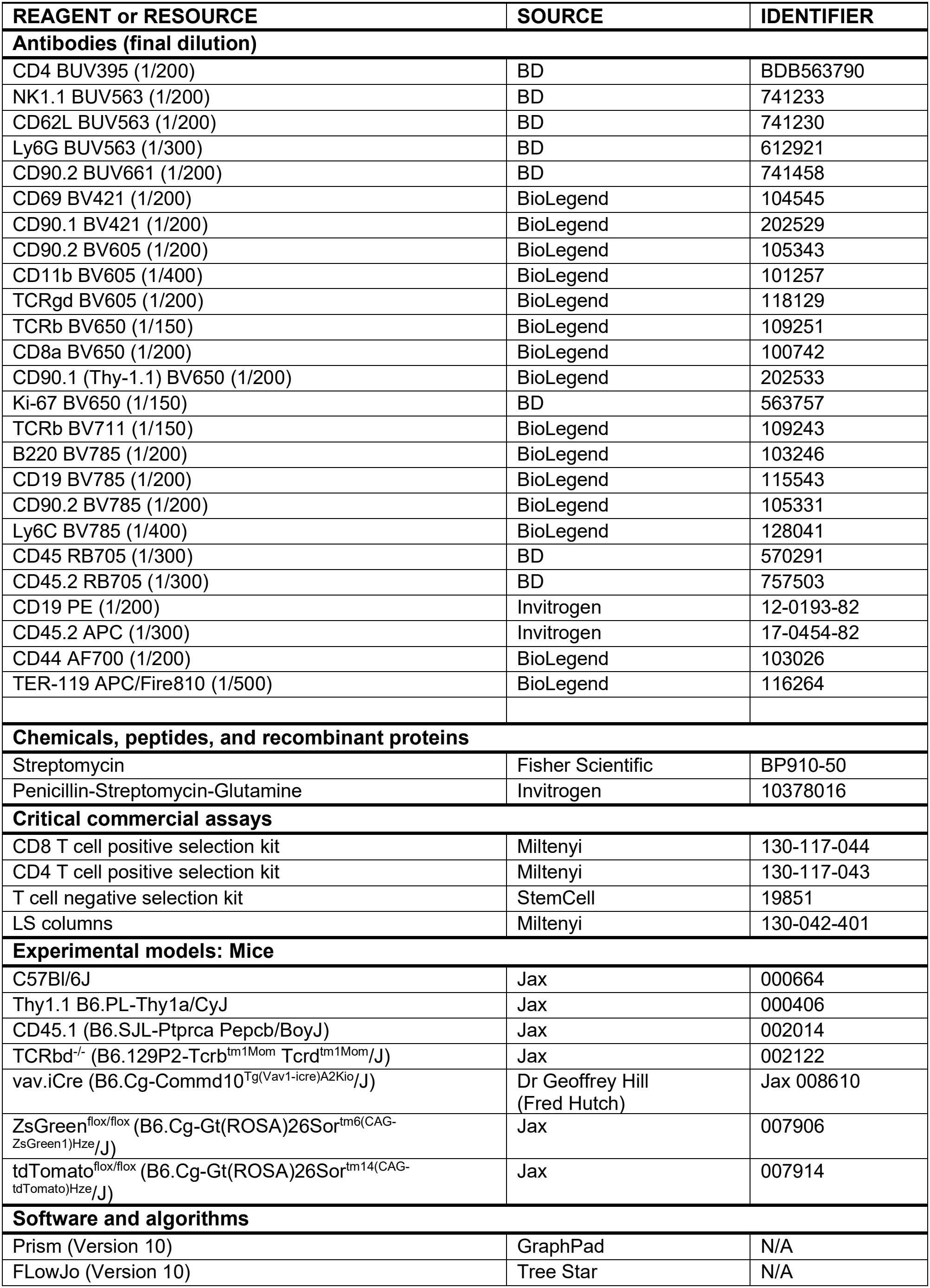
List of reagents and resources.

| **REAGENT or RESOURCE** | **SOURCE** | **IDENTIFIER** |
|---|---|---|
| **Antibodies (final dilution)** |  |  |
| CD4 BUV395 (1/200) | BD | BDB563790 |
| NK1.1 BUV563 (1/200) | BD | 741233 |
| CD62L BUV563 (1/200) | BD | 741230 |
| Ly6G BUV563 (1/300) | BD | 612921 |
| CD90.2 BUV661 (1/200) | BD | 741458 |
| CD69 BV421 (1/200) | BioLegend | 104545 |
| CD90.1 BV421 (1/200) | BioLegend | 202529 |
| CD90.2 BV605 (1/200) | BioLegend | 105343 |
| CD11b BV605 (1/400) | BioLegend | 101257 |
| TCRgd BV605 (1/200) | BioLegend | 118129 |
| TCRb BV650 (1/150) | BioLegend | 109251 |
| CD8a BV650 (1/200) | BioLegend | 100742 |
| CD90.1 (Thy-1.1) BV650 (1/200) | BioLegend | 202533 |
| Ki-67 BV650 (1/150) | BD | 563757 |
| TCRb BV711 (1/150) | BioLegend | 109243 |
| B220 BV785 (1/200) | BioLegend | 103246 |
| CD19 BV785 (1/200) | BioLegend | 115543 |
| CD90.2 BV785 (1/200) | BioLegend | 105331 |
| Ly6C BV785 (1/400) | BioLegend | 128041 |
| CD45 RB705 (1/300) | BD | 570291 |
| CD45.2 RB705 (1/300) | BD | 757503 |
| CD19 PE (1/200) | Invitrogen | 12-0193-82 |
| CD45.2 APC (1/300) | Invitrogen | 17-0454-82 |
| CD44 AF700 (1/200) | BioLegend | 103026 |
| TER-119 APC/Fire810 (1/500) | BioLegend | 116264 |
| **Chemicals, peptides, and recombinant proteins** |  |  |
| Streptomycin | Fisher Scientific | BP910-50 |
| Penicillin-Streptomycin-Glutamine | Invitrogen | 10378016 |
| **Critical commercial assays** |  |  |
| CD8 T cell positive selection kit | Miltenyi | 130-117-044 |
| CD4 T cell positive selection kit | Miltenyi | 130-117-043 |
| T cell negative selection kit | StemCell | 19851 |
| LS columns | Miltenyi | 130-042-401 |
| **Experimental models: Mice** |  |  |
| C57Bl/6J | Jax | 000664 |
| Thy1.1 B6.PL-Thy1a/CyJ | Jax | 000406 |
| CD45.1 (B6.SJL-Ptprca Pepcb/BoyJ) | Jax | 002014 |
| TCRbd<sup>-/-</sup> (B6.129P2-Tcrb<sup>tm1Mom</sup> Tcrd<sup>tm1Mom</sup>/J) | Jax | 002122 |
| vav.iCre (B6.Cg-Commd10<sup>Tg(Vav1-icre)A2Kio</sup>/J) | Dr Geoffrey Hill<br>(Fred Hutch) | Jax 008610 |
| ZsGreen<sup>flox/flox</sup> (B6.Cg-Gt(ROSA)26Sor<sup>tm6(CAG-ZsGreen1)Hze</sup>/J) | Jax | 007906 |
| tdTomato<sup>flox/flox</sup> (B6.Cg-Gt(ROSA)26Sor<sup>tm14(CAG-tdTomato)Hze</sup>/J) | Jax | 007914 |
| **Software and algorithms** |  |  |
| Prism (Version 10) | GraphPad | N/A |
| FLowJo (Version 10) | Tree Star | N/A |

Dams of the same experimental conditions were bred for 3-4 nights and were then regrouped together for approximately 15 days (until late pregnancy) to homogenize their microbiota. Pregnant females were separated and housed individually until parturition. Age matched offspring of both sexes were used in experiments. For cross-fostering experiments, pups were swapped to foster dams no more than 2 days post-birth. Only nulliparous dams were used for any experiment. In some cases, pups were tattooed at birth via 25G needle (Ketchum).

### Tissue processing

Neonatal mice (7 days old) were euthanized by systemic injection of 100µl of 2.5% avertin followed by decapitation prior to tissue collection. Mice of other developmental age were euthanized using CO_2_, followed by cervical dislocation. In some cases, neonates received retroorbital injection of 0.75µg anti-CD45.2-APC (Tonbo SKU 20-0454-U100, clone 104) 5 minutes after avertin injection to label leukocytes in the vasculature ^64^. Spleens and thymi were placed in cold complete media (Gibco RPMI 1640 supplemented with 2mM L-glutamine, 1mM sodium pyruvate, 100U/ml penicillin, 100mg/mL streptomycin) supplemented with 3% (v/v) FCS in in C-Tubes. Tissues were incubated in 5mL complete media (without FCS) containing 5µg/ml DNaseI and 1mg/mL Collagenase IV for 30min at 37°C, before to be homogenized using GentleMACS Dissociator (Miltenyi) to get single cell suspensions. The enzymatic reaction was stopped with the addition of 10 ml cold complete media and tissue homogenate was passed through a 70μm Filter (Fisher). Cells were pelleted at 475x*g* and resuspended in 1 ml ACK lysing buffer (Gibco A10492-01) for 10 min at RT to lyse the red blood cells and neutralized using cold complete media. Cells were next pelleted at 475x*g* and the pellet was directly resuspended in complete media, EasySep buffer (StemCell 19856) or PBS containing 0.5% BSA and 2mM EDTA for downstream analysis or T cell isolation.

### T cell isolation

T cells were isolated from single cell suspensions. In some experiments, T cells were isolated using Miltenyi positive selection beads for CD8+ T cells (130-117-044), and CD4+ T cells (130-117-043) following the manufacturer’s instructions. In some other experiments, total T cells were isolated either using negative selection kit from StemCell (19851) following the manufacturer’s instructions prior to staining for flow cytometric analysis.

### Hematopoietic progenitor cells isolation

Femur bones and spine were collected from 11 days old pups, only femur were collected from adult mice. Bones were placed in 5 mL cold complete media, and homogenized using GentleMACS Dissociator (Miltenyi) to get single cell suspensions. Suspensions were passed through a 70μm Filter (Fisher). Cells were pelleted at 475x*g* for 5 min. and the pellet was directly resuspended in EasySep buffer (StemCell 19856) for progenitor isolation. Hematopoietic progenitor cells were isolated using StemCell kit (19856) following the manufacturer’s instructions prior to staining for flow cytometric analysis.

### EdU staining

For EdU staining, pups were injected systemically with 200µg of EdU (Invitrogen C10418) in 40µL of PBS total one day prior to euthanasia. To assess proliferation, in T cells were isolated from the pooled spleen of 4-6 cross-fostered littermates, stained with surface markers, before to be fixed and stained intracellularly for EdU detection following the manufacturer’s instructions. EdU+ cells were defined as Pacific Blue+ after flow cytometric analysis.

### Flow cytometry

2-5×10^6^ cells were incubated for 15 minutes at room temperature in 55 ul of fixable Ghost Dye Violet 510 (Tonbo 13-0870-T100) or Ghost Dye Red 780 (Tonbo 13-0865-T500) and Fc Shield (1/200 – Tonbo 70-0161-U100) diluted in FACS buffer (PBS supplemented with 2% (v/v) FCS and 2mM EDTA; Sigma-Aldrich). 55µL of the extracellular antibody stain diluted in FACS buffer was added and cells were incubated for 30min at 4°C. After staining, 100ml FACS buffer was added, and cells were centrifuged at 475*g* for 5min. For intracellular staining, cells were fixed and permeabilized using the Foxp3/Transcription Factor Staining Buffer Set (ThermoFisher Scientific 00-5523-00) for 30min at room temperature. Cells were centrifuged at 685*g* for 5min and washed with 200ml of Foxp3 Perm/Wash buffer and centrifuged at 685*g* for 5min. The pellet was then resuspended in intracellular antibody staining mix and incubated at room temperature for 1hr. Cells were washed with 150 µL Perm/Wash, centrifuged at 685*g* for 5min, and resuspended in 200µL of Perm/Wash. The stained cells were filtered with a FACS plate or tube strainer prior to FACS analysis using a BD FACSymphony A5 High-Parameter Cell Analyzer or a Cytek Aurora spectral cytometer (Fred Hutch Cytometry Core, RRID:SCR_022613). Beads (UltraComp eBeads or Spectral UltraComp eBeads, Invitrogen) stained with individual antibodies were used for compensation. zsGreen+ or tdTOM+ blood lymphocytes were used for compensation. The list of antibody clones/dyes and concentrations used are detailed in Table 1. All data were analyzed in FlowJo, version 10.

